# Exploring P-element invasion dynamics in experimental *Drosophila simulans* populations through variance-based sensitivity analysis

**DOI:** 10.64898/2026.12.04.771372

**Authors:** Anna Maria Langmüller

## Abstract

Transposable elements (TEs) are DNA sequences that can move and proliferate within genomes of a wide range of species. TE invasions are shaped by interactions among TE activity, TE-induced fitness costs, and host defense mechanisms. Individual-based simulation frameworks offer a flexible and powerful way for studying how these factors jointly shape TE invasion dynamics. However, comprehensive analyses of such individual-based simulation frameworks can be computationally demanding. Here, we use a Gaussian Process surrogate model to overcome this limitation and conduct time-resolved, variance-based sensitivity analyses of an individual-based P-element invasion model tailored to experimental *D. simulans* populations. We show that the factors driving P-element invasion dynamics, defined here as the trajectory of P-element copy number per haploid genome over time, change rapidly throughout the invasion process. TE activity is a key driver of early invasion dynamics, whereas host defense mechanism and TE-induced fitness costs become increasingly important as the TE invasion progresses. When paramutations, a host defense mechanism complementary to piRNA clusters, are included in the simulation framework, they emerge as a major driver of P-element copy number variation during later invasion stages. We further calibrated the surrogate model against two experimental evolution studies tracking P-element invasions in replicate *D. simulans* populations under contrasting temperature regimes. The calibration results suggest that P-element-induced fitness costs are temperature-dependent, with stronger purifying selection inferred at higher temperature. This study highlights the power of combining computational modeling with variance-based sensitivity analysis for understanding nonlinear TE invasion dynamics.

## INTRODUCTION

Transposable Elements (TEs) are DNA sequences that can move and multiply within their host genome. Although TEs can impose fitness costs on their hosts, they can be found in almost all eukaryotes [1], and their evolutionary success has fascinated biologists for almost a century [2]. TE invasions are typically complex processes shaped by many interacting factors, such as TE activity, fitness costs, and host defense mechanisms [3]. Simulation-based approaches offer a powerful way to study how these different factors shape TE invasions and evaluate competing hypotheses by comparing simulation outcomes with empirical data [4–11]. Simulation-based approaches that model individual organisms, commonly known as individual-based models, allow simulations to be tailored to the characteristics of specific TEs or host genomes. However, while individual-based models allow us to simulate TE invasions with a high level of biological realism, this comes at a cost. As the biological realism grows, so does the number of model parameters, and individual-based models become increasingly challenging to analyze [12].

Because TE invasions are shaped by many interacting factors, their dynamics are often nonlinear. In individual-based models, this makes it difficult to accurately quantify the effect of single parameters by varying one parameter at a time. Global, variance-based sensitivity analysis can help mitigate this problem [13]. Approaches such as the Sobol’ method [14,15] quantify the relative contribution of parameters as well as their interactions to variance in model output. This paves the way for a deeper understanding of the key drivers of simulated TE invasion dynamics. However, conducting enough simulation runs for a comprehensive sensitivity analysis with the individual-based model can be computationally very demanding, especially for models with many parameters.

Statistical emulators, computationally efficient machine-learning surrogates that approximate the behavior of the individual-based model can overcome this limitation [16,17]. Instead of running the individual-based model for every possible scenario, the emulator learns the relationship between individual-based model inputs (e.g., TE transposition rate) and output (e.g., TE copy number in the host genome) from a subset of simulation runs. Once trained, the emulator can predict individual-based model output in a fraction of the original simulation time. This makes it possible to generate the data necessary for a robust and comprehensive sensitivity analysis, which, in turn, provides meaningful insights into complex, nonlinear TE invasion dynamics.

In this study, we use variance-based sensitivity analyses to quantify the relative importance of TE activity, TE-induced fitness costs, and host defense mechanisms in shaping simulated TE invasion dynamics, which we define as the temporal trajectories of TE copy number per haploid genome. Specifically, we build on a previously developed individual-based modeling framework [10] coupled with a statistical emulator to study P-element invasion dynamics in experimental *Drosophila simulans* populations. The P-element is a well-studied 3-kb long DNA transposon [18–20] that can invade both natural and experimental *Drosophila* populations over just a few dozen generations [21]. Our time-resolved sensitivity analyses show that the key drivers of P-element invasion dynamics change rapidly over time and interact with one another. Furthermore, the strength of purifying selection necessary to explain P-element invasion dynamics in experimental populations depends on the presence of paramutations (= a host defense mechanism) and varies with temperature. More broadly, this study highlights the value of variance-based sensitivity analysis for understanding complex evolutionary dynamics such as TE invasions.

## MATERIAL & METHODS

### Individual-based P-element invasion model

To study the relative importance of TE activity, TE-induced fitness costs, and host defense mechanism throughout a TE invasion, we modified a previously published individual-based P-element invasion model [10]. Specifically, we implemented three model variants using SLiM (v4.1) [22]: “basic”, “excision”, and “paramutation” model variants. The basic model, which assumes copy-and-paste propagation of P-elements, corresponds to the model used in the main analysis of Langmüller *et al.* (2025) [10], except for a change in the initial distribution of P-elements (see below). The excision model extends the basic model by allowing for cut-and-paste propagation of the P-element. The paramutation model accounts for an additional host-defense mechanism (i.e., paramutations), and its implementation follows Scarpa *et al.* (2023) [9].

All model variants simulate P-element invasion dynamics during experimental evolution in *D. simulans* and are based on the design of a specific experimental evolution study [8,23,24]. Figure 1 provides a conceptual overview of the simulation framework, and Table 1 provides an overview of all varied model parameters and their ranges. The individual-based model tracks the average P-element copy number per haploid genome in a panmictic, outcrossing *D. simulans* population with a constant population size (N=1,000) and non-overlapping generations. The simulation runs for 100 generations, and P-element copy numbers are recorded every 10 generations. Given that the P-element can invade natural *D. simulans* populations within a few dozen generations [21], we considered generation 100 a reasonable endpoint for the analysis.

**Figure 1.**
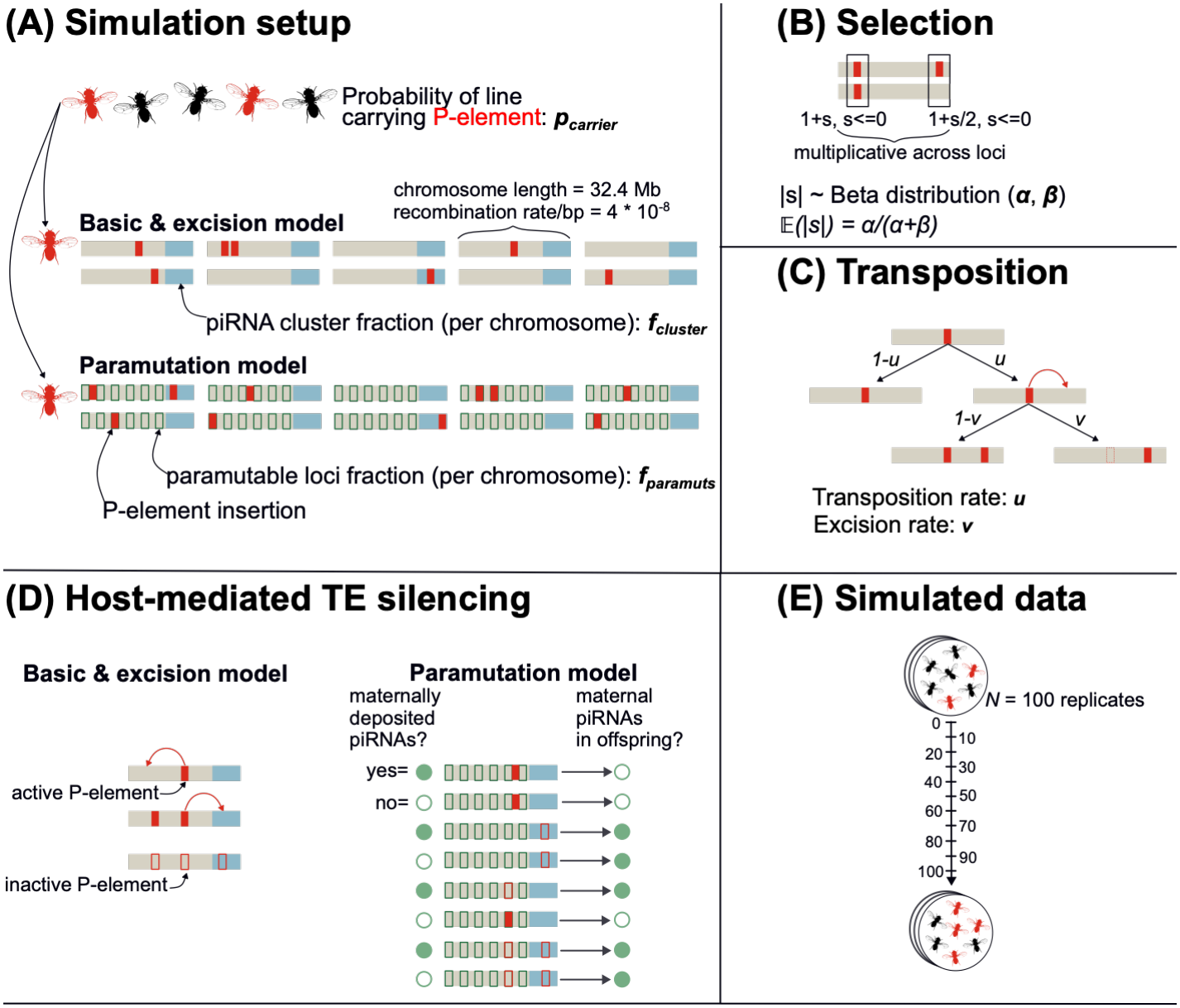
Schematic overview of the individual-based model for simulating P-element invasions in experimental *D. simulans* populations (adapted from Langmüller *et al.* 2025) [10]. (A) *Simulation setup:* The ancestral population (N = 1,000 flies) consists of a mix of 200 inbred isofemale lines (5 isogenic flies per line), where each line carries the P-element with probability *p*_carrier_. If a line carries the P-element, all initial P-element insertions are heterozygous. We simulated five chromosomes, each 32.4 Mb in length, with a uniform recombination rate of 4*10^-8^ per base pair per generation. A fraction *f*_cluster_ of each chromosome is a piRNA cluster (light-blue rectangle), which has the potential to silence TEs regardless of whether maternally deposited piRNAs are present. Additionally, in the paramutation model, the non-piRNA-cluster chromosome fraction contains evenly spaced paramutable loci (green-bordered rectangles), with their density controlled by the parameter *f*_param_. These loci can silence TEs in the presence of maternally deposited piRNAs. (B) *Simulated selection regime:* For each P-element insertion, the absolute value of the selection coefficient is drawn from a beta distribution with shape parameters *α* and *β*. Fitness effects are co-dominant (*h* = 0.5) and are multiplicative across loci. We only simulate negative selection (s<=0). (C) *P-element transposition:* Every active P-element copy transposes with a probability *u* per generation. If a P-element transposes, it does so via a cut-and-paste event (i.e., excision from the original insertion site) with probability *v*, and via a copy-and-paste event (i.e., the original insertion site remains) with probability 1-*v*. In the basic model, only copy-and-paste transposition was modeled (i.e., *v* = 0). (D) *Host-mediated TE silencing:* In the basic and excision model, the P-element remains active until at least one P-element transposes into a piRNA cluster. In the paramutation model, TE silencing can either be triggered by piRNA cluster insertions or by P-element insertions at paramutable loci, if maternally deposited piRNAs are present. (E) *Simulated data:* For each parameter combination, we run 100 independent simulations and recorded the average P-element copy number between generation 0 and 100 every 10^th^ generation.

**Table 1.**
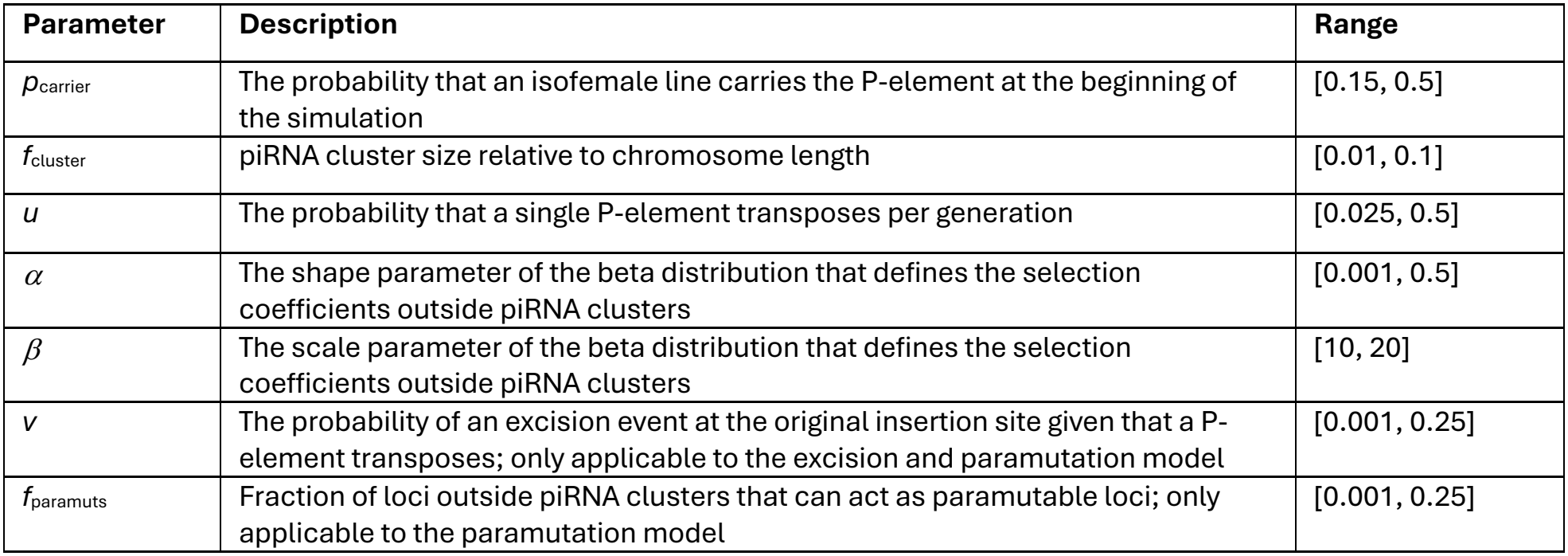
Model parameters of the individual-based P-element invasion model and their ranges. The range of *p*_carrier_ was informed by a previous study, which reported that 25 – 44 % of the isofemale lines used in the experimental evolution study are P-element carriers [33]. The range of *f*_cluster_ was informed by the estimate that about 3.5% of the *D. melanogaster* genome act as piRNA cluster [27]. However, given that piRNA clusters are challenging to assemble [37], we allowed *f*_cluster_ to vary. The lower bound of *u* is informed by the effective transposition rate *u’* between generation 0 and 10 in the cold regime EE study. Assuming exclusive copy-and-paste propagation (i.e., *v = 0*) and no host suppression at the beginning of the P-element invasion, we expect that the P-element copy number (*CN*) increases exponentially with time (i.e., *CN*_10_ = *CN*_0_ × (1 + *u*′)^10^) where *CN_0_* is the initial P-element copy number. The upper bound for *u* was chosen such that P-element invasions remain possible even in the presence of strong selection. Note that the three model types differ in the number of parameters: the basic model has five (d=5; p*_carrier_*, f*_cluster_*, *u*, α, β), the excision model adds *v* (d=6); and the paramutation model adds *f*_paramuts_ (d=7) to the excision model.

| **Parameter** | **Description** | **Range** |
|---|---|---|
| *p*<sub>carrier</sub> | The probability that an isofemale line carries the P-element at the beginning of the simulation | [0.15, 0.5] |
| *f*<sub>cluster</sub> | piRNA cluster size relative to chromosome length | [0.01, 0.1] |
| *u* | The probability that a single P-element transposes per generation | [0.025, 0.5] |
| *α* | The shape parameter of the beta distribution that defines the selection coefficients outside piRNA clusters | [0.001, 0.5] |
| *β* | The scale parameter of the beta distribution that defines the selection coefficients outside piRNA clusters | [10, 20] |
| *v* | The probability of an excision event at the original insertion site given that a P-element transposes; only applicable to the excision and paramutation model | [0.001, 0.25] |
| *f*<sub>paramuts</sub> | Fraction of loci outside piRNA clusters that can act as paramutable loci; only applicable to the paramutation model | [0.001, 0.25] |

Each individual has a diploid genome that consists of five chromosomes, each 32.4 Mb long [25] and with a constant recombination rate of 4*10^-8^ per base pair per generation [26]. The end of each chromosome contains a piRNA cluster whose length is determined by the model parameter *f*_cluster_, which specifies the fraction of the chromosome length occupied by the cluster. In invertebrates, piRNA clusters are a major source of piwi-interacting RNAs (piRNAs), small RNAs that play an important role in silencing TEs [27]. Both the basic and excision model use the classic trap model as host defense [28,29]. Under the trap model, P-element transposition completely ceases if an individual carries at least one P-element insertion within a piRNA cluster.

In addition to piRNA clusters, individuals in the paramutation model have evenly spaced paramutable loci located outside of piRNA clusters [9]. Each locus corresponds to a single base pair, and the frequency of paramutable loci is determined by the model parameter *f*_paramuts_, which specifies the fraction of paramutable loci. When a P-element inserts into one of these loci, it can trigger P-element silencing (i.e., become an active paramutation) if the individual also carries maternally deposited piRNAs (e.g., produced by a piRNA cluster insertion or an active paramutation in the mother) [9,30,31]. The presence/absence of maternally deposited piRNAs was modeled as a binary trait. Because P-element silencing via paramutations requires both maternally deposited piRNAs and a P-element insertion at a paramutable locus, it may be lost in the next generation if the P-element insertion at the paramutable locus is not passed on to the offspring and only the maternally deposited piRNAs are present [9]. Because piRNAs are transmitted maternally, the paramutation model variant distinguishes between males and females, whereas the basic and excision model simulate obligatory outcrossing individuals, but do not explicitly distinguish between sexes.

The ancestral population is initialized by mixing 200 isogenic fly strains (isofemale lines, 5 isogenic flies per line). Each line carries the P-element with probability *p*_carrier_. Unlike Langmüller *et al.* (2025), who used a Poisson distribution, we modeled the initial P-element copy number in P-element carrying lines using a negative binomial distribution to account for overdispersion in DNA transposon copy numbers [32] in all model variants. The distribution parameters of the negative binomial distribution were chosen such that simulations matched empirical P-element copy numbers from the ancestral population. In each simulation run, the observed average P-element copy number per haplotype (0.86 P-element copies per haploid genome) and the model parameter *p*_carrier_ are used to determine the success probability of the negative binomial distribution. To inform the number-of-successes parameter of the negative binomial distribution, we estimated the variance in P-element copy number per haplotype from 12 isofemale lines (Figure S6 in Hill *et al.* 2016) [33] using WebPlotDigitizer (v5) [34]. All initial P-element insertions are heterozygous, and P-elements are the only variants modeled.

When the P-element is active, each copy transposes with probability *u* per generation. In the basic model, P-elements propagate exclusively through a copy-and-paste mechanism. This simplification is based on empirical evidence that P-elements can increase in copy number by transposing into unreplicated DNA during cell division [35] and by using chromatid-mediated gap repair following excision [36]. In the excision and paramutation models, P-elements also excise from their original insertion sites with probability *v* during each transposition event (i.e., they can propagate via cut-and-paste).

We assumed that P-element insertions within piRNA clusters are neutral (selection coefficient *s* = 0). For P-element insertions outside piRNA clusters, the absolute value of *s* is drawn from a beta distribution with shape parameters *α* and *β*. Because we modeled only negative selection against P-element insertions, all *s* values are multiplied by -1 such that all *s* <= 0. Fitness effects of P-element insertions are additive. Thus, at a single locus, individuals without a P-element insertion have fitness 1, heterozygotes have fitness 1 + *s*/2, and individuals homozygous for the P-element insertion have fitness 1 + *s*. Fitness is multiplicative across loci.

### Gaussian Process surrogate model

To efficiently generate the data necessary for a comprehensive variance-based sensitivity analysis, we used statistical emulation [16,17]. Specifically, we trained Gaussian Process (GP) [38] surrogate models to approximate the dynamics of the individual-based model variants from a limited number of simulation runs following Langmüller *et al.* 2025 [10]. GPs are particularly well-suited for statistical emulation, because they can efficiently interpolate between sparsely sampled data points [38].

We trained one GP for each model variant (basic, excision, paramutation) in Python (v3.11.15) using GpyTorch (v1.12) [39]. Specifically, we used a multi-task GP [40] to model the relationship between 10 tasks (i.e., the P-element copy number per haploid genome from generation 10, 20, 30, …, 100) and the model parameters (Table 1, basic model: d=5 parameters, excision model: d=6, paramutation model: d=7). Prior to training, we normalized all input parameters to [0, 1] using the minimum/maximum values observed in the respective training data. To account for the temporal correlation in P-element copy numbers during an invasion, we used a rank-1 covariance structure between tasks. For the covariance between input data points, we used a radial basis function kernel [38]. We assumed a constant prior mean of zero, such that, in the absence of any observed data, the GP predicts a P-element copy number of zero.

We trained the GP on a training dataset generated by Latin Hypercube Sampling (LHS), which ensures an even distribution of points in a high-dimensional parameter space. The training dataset consisted of 1,500 (basic), 2,000 (excision), and 2,500 (paramutation) simulation runs. For training, we used the Adam optimizer with a learning rate of 0.01 [41]. One training round consisted of 50 gradient steps. After each training round, we saved the trained GP and evaluated its performance against an independent validation dataset consisting of 3,000 (basic), 4,000 (excision), and 5,000 (paramutation) LHS points using normalized root mean square error (NRMSE). Training continued until no improvement in validation NRMSE was observed for 15 consecutive training rounds. For all subsequent analyses, we selected the trained GP from the training round with the lowest validation NRMSE (basic: 29, excision: 27, paramutation: 9). To evaluate the accuracy of these final GPs, we predicted P-element copy number trajectories for an independent test dataset consisting of 5,000 (basic), 7,000 (excision), and 10,000 (paramutation) LHS points and calculated NRMSE for each predicted generation.

### Sensitivity analysis

We conducted global variance-based sensitivity analysis using the Sobol’ method [15] implemented in the Python library SALib (v1.4.7) [42]. We evaluated Sobol’ samples using the trained GP surrogate models described above rather than running the individual-based model directly, which would be computationally prohibitive for the required sample sizes. The Sobol’ method quantifies the relative contribution of individual model parameters and their interactions to the variance in model output [14,15]. These relative contributions are expressed as dimensionless indices, which are normalized by the total model output variance and range from 0 to 1. The first-order index captures the contribution of individual parameters to the output variance, excluding interactions with other parameters. Second-order indices capture the contribution of pairwise interactions. Total-effect indices capture the overall contribution of each parameter, which includes all interactions of any order with other parameters [43]. First-order Sobol’ indices sum to one only if no parameter interactions are present. The sum of total-effect indices is typically greater than one because any interaction between two or more parameters contributes to the total-effect index of each of the parameters involved in the interaction.

To calculate Sobol’ indices, the total number of required data points scales with *n* * (2\**d* + 2), where *n* is the base sample size, and *d* is the number of model parameters (*d* = 5 (basic), *d* = 6 (excision), *d* = 7 (paramutation)) [42]. We chose *n* = 2^17^ for the sensitivity analyses of the basic and excision models, and *n* = 2^18^ for the paramutation model. We set the parameter bounds for each sensitivity analysis to the minimum and maximum values of each parameter observed during training of the respective GP.

### Model calibration to empirical data

To assess whether the trained GP surrogate models can predict observed P-element invasion dynamics, we evaluated 10^7^ LHS-sampled data points for each model variant. The GP surrogate models allowed for rapid predictions. For the paramutation model, which is the most complex model variant with the largest number of input parameters (d = 7), predicting P-element invasion dynamics for 10^7^ different parameter combinations took less than 10 minutes on a NVIDIA L40S GPU (47.7 GB VRAM).

We compared GP predictions with empirical data from two experimental evolution (EE) studies, each consisting of three independently evolving *D. simulans* populations in which P-element invasion dynamics were tracked. The two studies are described in detail in Kofler *et al.* 2018 and Kofler *et al.* 2022 [8,24]. These two EE studies differed in temperature regime and duration. In the “hot regime” study, *D. simulans* populations were exposed to a cycling temperature regime of 28/18°C (12-hour cycle) for 60 generations. In the “cold regime” study, populations derived from the same ancestral population as the hot regime were exposed to a cycling temperature regime of 20/10°C (12-hour cycle) for 100 generations. Estimated P-element copy numbers per haploid genome for each evolutionary replicate and sequenced time point are available in Table S2 of Kofler *et al.* 2022 [8].

To quantify the agreement between GP predictions and empirical data for each parameter combination, we computed the root mean square error (RMSE) between the single predicted and three observed P-element copy numbers at each sequenced time point and normalized it by the mean observed copy number at that time point. For each EE study, we summed these per-generation NRMSEs (6 for the hot regime, 10 for the cold regime) to generate a single, dimensionless fit statistic (NRMSE_sum_), to which each time point contributes equally regardless of the absolute P-element copy number at that time point. Note that because the two EE studies differ in the number of sequenced generations, their NRMSE_sum_ values are not directly comparable.

### Statistical analysis

We performed statistical analyses using the R statistical computing environment (v4.2.1) [44]. We declared significance at an alpha cut-off of 5 %.

### Code & data availability

Information regarding data availability and processing of the empirical data used in this study can be found in Kofler *et al.* 2018 and Kofler *et al.* 2022 [8,24]. Individual-based P-element invasion models implemented in SLiM, trained GP models, code, simulated data and results are available at https://github.com/AnnaMariaL/Pele3-preprint.git (release v1.0-preprint).

## RESULTS

### Simulated P-element invasions vary across the sampled parameter ranges

Variance-based sensitivity analysis is a powerful tool for identifying the relative importance of model parameters in nonlinear systems [43]. However, for it to be informative, it requires variation in model output across the chosen parameter ranges. We therefore first explored whether simulated time-resolved P-element copy number trajectories (i.e., P-element invasion dynamics) varied across the sampled parameter ranges (Table 1).

For each model variant, we visualized the range of simulated P-element invasion dynamics (Figure 2). The simulated P-element invasion dynamics varied considerably across the sampled parameter ranges. For example, in generation 100, P-element copy numbers per haploid genome ranged from 0.71 to 143.33 in the basic model, from 0.68 to 165.98 in the excision model, and from 0.69 to 74.05 in the paramutation model (Figure 2A). The simulated P-element invasion dynamics also differed in shape. They varied from gradual, linear increases in P-element copy number to rapid initial increases followed by a relatively stable plateau (Figure 2B).

**Figure 2.**
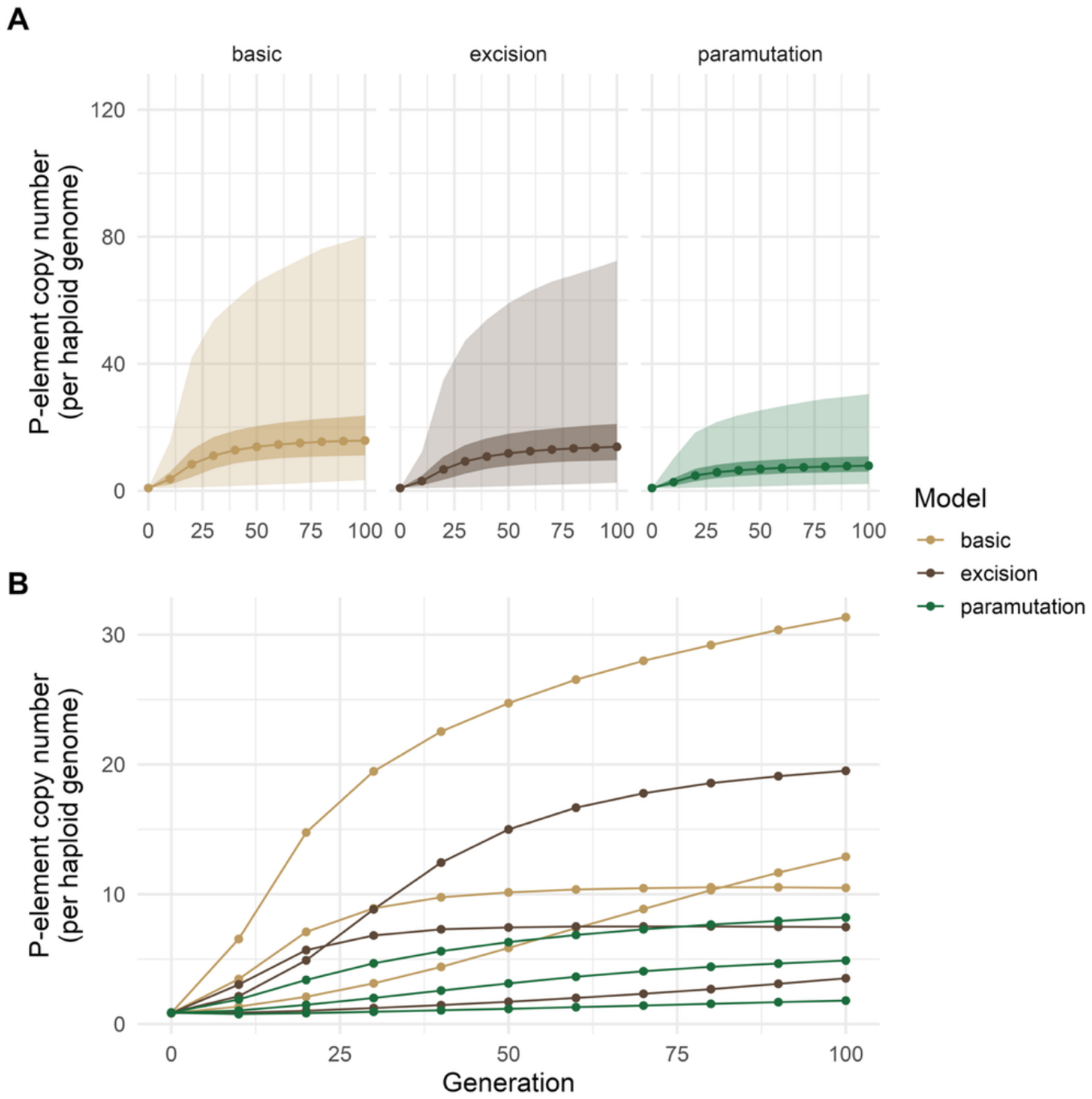
Simulated P-element invasion curve range. (A) Ranges of P-element invasion dynamics simulated with the individual-based model across the chosen parameter ranges (Table 1) grouped by model type (panels). Points show the median copy number per generation; ribbons represent the 25^th^ – 75^th^ percentile (dark) and 1^st^ –99^th^ percentile (light). A total of 5,000 (basic), 7,000 (excision) and 10,000 (paramutation) different parameter combinations were simulated. (B) Examples of simulated P-element invasions dynamics using the individual-based model, colored by model type.

Next, we assessed how accurately the GP surrogate models reproduced the behavior of the individual-based models. Across all model variants, the GP surrogates accurately predicted P-element invasion dynamics, with NRMSE values below 0.06 at all time points (Figure S1). All GPs slightly underestimated P-element copy numbers for parameter combinations which resulted in exceptionally high P-element copy numbers with the individual-based model (Figure S1). This is likely caused by a scarcity of such parameter combinations in the training data, which may have limited the GPs from learning these rare outcomes. Due to the scarcity of these scenarios, GP predictions for these parameter combinations may be more strongly influenced by the GP prior, which was specified as a constant mean of zero. However, since these high copy number scenarios were extremely rare and the GPs accurately approximated the behavior of the individual-based models for the vast majority of parameter combinations, we used the GPs for all subsequent analyses in this study.

### Paramutations are a powerful alternative host defense mechanism

To assess the effect of individual model parameters and their interactions on simulated P-element invasion dynamics, we conducted variance-based sensitivity analysis using the Sobol’ method [15]. In this approach, the effect of a parameter (e.g., piRNA cluster size *f*_cluster_) on model output variance (i.e., P-element copy number per haploid genome) is quantified with dimensionless indices scaled to range from 0 to 1. The higher the index, the greater the proportion of model output variance explained by that parameter. First, we conducted sensitivity analysis for the endpoint of the simulated P-element invasion dynamics (generation 100).

The piRNA cluster size (*f*_cluster_) and the shape parameter of the beta distribution determining the strength of selection against P-element insertions outside of piRNA clusters (α) are the key drivers of P-element copy number variation in the basic and excision model variant at generation 100 (Figure 3). In both model variants, *f*_cluster_ and α have total-effect Sobol’ indices of at least 0.492. For both parameters, the total-effect indices are higher than the first-order indices, indicating that interactions contribute to the effects of *f*_cluster_ and α on variation in P-element copy number. We observed the largest second-order Sobol’ index, which quantifies the contribution of pairwise interactions to model output variance, between *f*_cluster_ and α (basic model: 0.168, excision model: 0.152, Figure 3). This interaction makes intuitive sense, because a P-element invasion can be controlled by either an effective host defense (i.e., a higher *f*_cluster_ value, which controls the size of the genome capable of silencing P-element transposition in both model variants), or strong negative selection against P-element insertions (i.e., larger α values). These two mechanisms may partly compensate for one another, such that stronger host defense reduces the necessary contribution by negative selection and vice versa [11].

**Figure 3.**
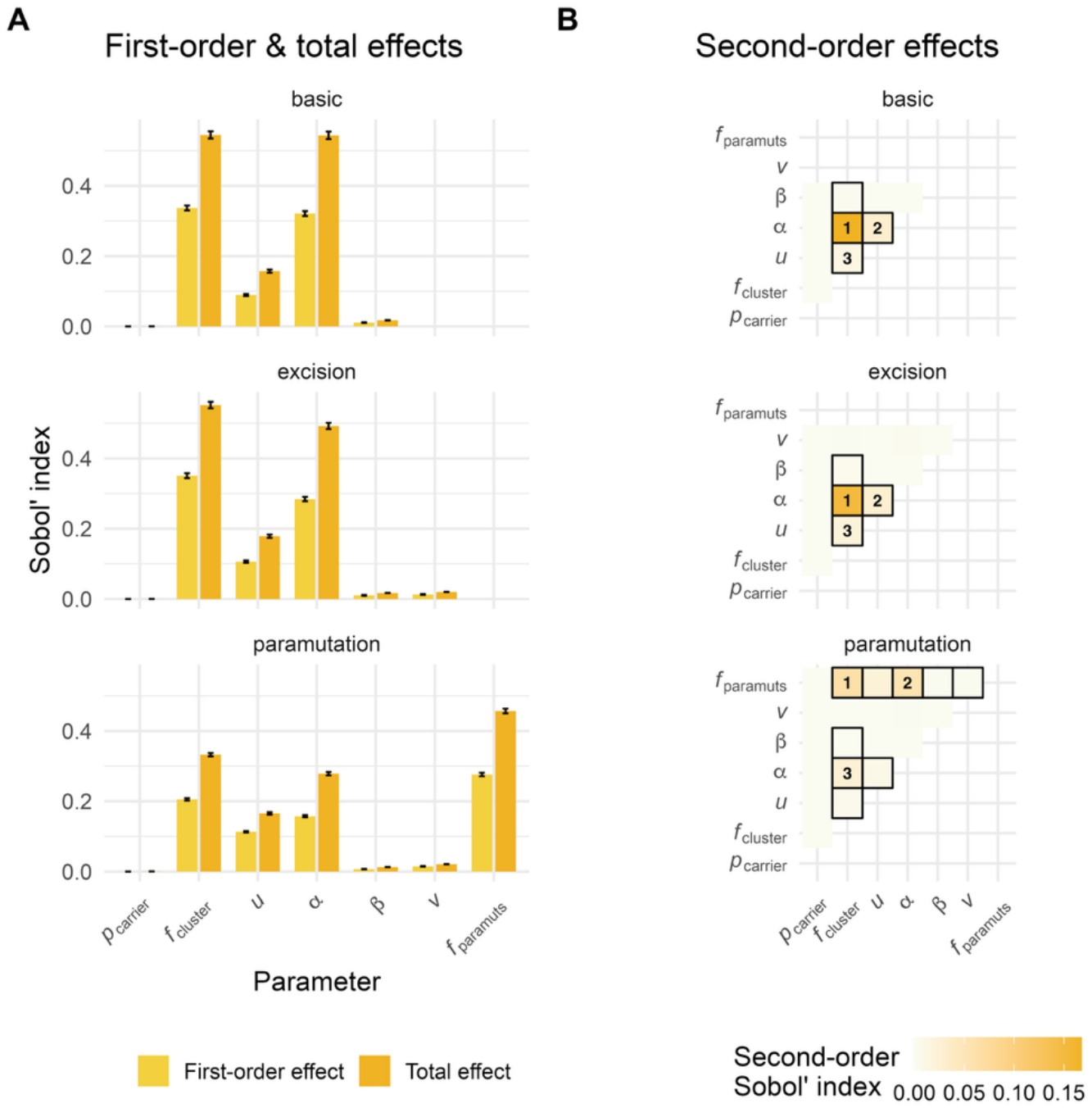
Global sensitivity analysis for P-element copy number at generation 100. (A) First-order and total effects across the chosen parameter ranges (Table 1) for each model type. Error bars show the 95 % confidence intervals of the Sobol’ indices estimates. (B) Second-order effects (i.e., the pairwise interaction strength between two parameters) across the chosen parameter ranges (Table 1) for each model type. Second-order effects with a 95 % confidence that does not overlap zero have a black border. The top three second-order effects are marked with numbers. We evaluated 1,572,864 (basic model), 1,835,008 (excision model), and 4,194,304 (paramutation model) points for the sensitivity analysis.

Although *f*_cluster_ and α remain major drivers (total-effect indices of at least 0.279) of variation in P-element copy number at generation 100 in the paramutation model variant, *f*_paramuts_ has the highest total-effect (0.457) and first-order (0.276) index. This means that, across the evaluated parameter ranges (Table 1), the fraction of paramutations outside piRNA clusters is an important driver of P-element copy number variation at the endpoint of our simulations. This is biologically plausible, because previous work has shown that paramutations may provide an alternative host defense mechanism that can partly compensate for smaller piRNA clusters and/or weaker selection against P-element insertions [9]. Consistent with these potential interactions, we observed that *f*_paramuts_ has second-order indices > 0 with both *f*_cluster_ (0.064) and α (0.054).

Across all model variants, *p*_carrier_ (the probability that an isofemale line carries the P-element) and β (the scale parameter of the beta distribution determining the strength of selection against P-element insertions outside of piRNA clusters) contribute little to the variance in P-element copy number at generation 100. Their total-effect indices do not exceed 0.017 in any model variant. The lower bound of 0.15 for *p*_carrier_ (Table 1) was informed by previous work [33] and appears to be sufficient for the P-element to segregate in all simulation scenarios after 100 generations. Any variation of *p*_carrier_ within the evaluated parameter ranges has relatively little influence on P-element copy number at this time point, which is more strongly shaped by other parameters. In the evaluated parameter ranges, α is much smaller than β and varies over a wider range of values. Thus, varying α is expected to have a greater influence on the mean selection coefficient of P-element insertions outside piRNA clusters than varying β. This explains the low total-effect indices of β.

In the excision and paramutation models, *v* (the excision probability of a P-element at its original insertion site following transposition), also contributes little to the variance in P-element copy number at generation 100, with total-effect Sobol’ indices not exceeding 0.021. The small contribution of *v* can be explained by the difference between the model parameter *u*, which defines the transposition probability per P-element and generation in the absence of any host defense, and the effective transposition rate in the simulations. As the P-element invasion progresses, the effective transposition rate (i.e., the actual rate of P-elements that transpose per generation) can be substantially reduced due to host defense. In later generations, P-element activity is often at least partly reduced by insertions into piRNA clusters or, in the paramutation model, by active paramutations. This means that the effective transposition rate and with it the actual rate of excision events may be very low in many simulation scenarios after 100 generations. Thus, variation in *v* is expected to have only a limited effect on the P-element copy number at this timepoint.

### Key drivers of P-element invasion dynamics change rapidly over time

To explore how the key drivers of P-element invasion dynamics change over time, we performed additional sensitivity analyses at intermediate timepoints (generations 10, 20, …, 90). Because Sobol’ indices quantify the contribution of each parameter relative to the total variance in model output, they allow us to compare the relative importance of parameters across timepoints even when average model outcomes (i.e., P-element copy number per haploid genome) differ. Across model variants and time points, the total-effect Sobol’ indices of the main drivers of variance in P-element copy number are higher than their corresponding first-order indices (Figure 4). This indicates that parameter interactions contribute to variance in model output, consistent with the results at generation 100 (Figure 3).

**Figure 4.**
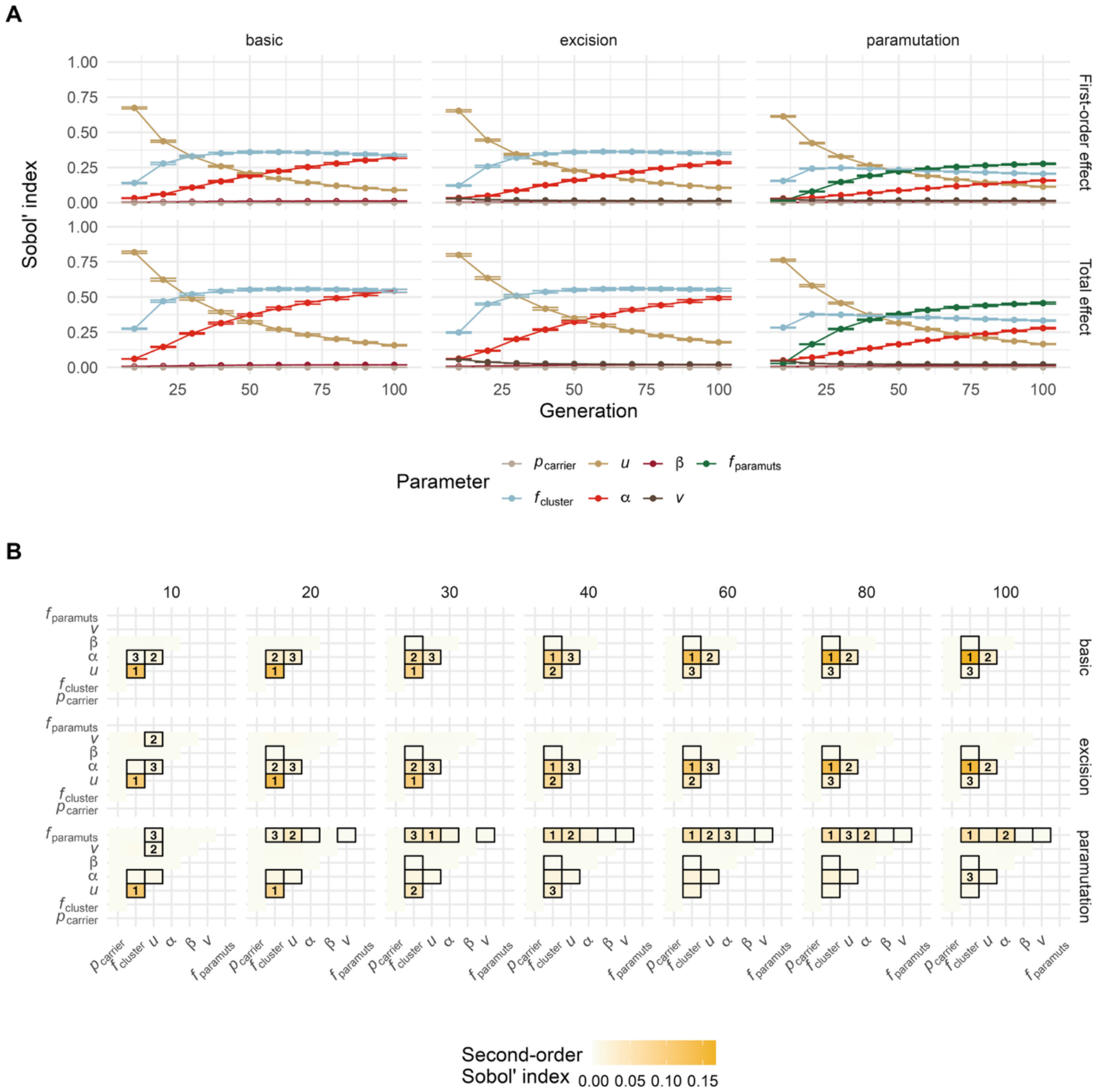
Time-resolved global sensitivity analysis. (A) First-order (top row) and total effects (bottom row) across the chosen parameter ranges (Table 1) for each model parameter (colors) and model type (columns). Error bars show the 95 % confidence interval for each estimate. (B) Second-order effects at selected generations (columns) for the three model types (rows). Black borders highlight second-order effects with 95 % confidence intervals that do not overlap zero. Numbers mark the three largest second-order effects. We evaluated 1,572,864 (basic model), 1,835,008 (excision model), and 4,194,304 (paramutation model) points for the sensitivity analysis.

The key driver of variation in P-element copy number at the onset of a P-element invasion is the transposition probability *u*. Across all model variants, *u* has the highest first-order (0.673 (basic), 0.653 (excision), 0.613 (paramutation)) and total-effect (0.818 (basic), 0.799 (excision), 0.762 (paramutation)) indices at generation 10. As the P-element invasion progresses, however, the relative importance of *u* declines, and after 30–40 generations, *f*_cluster_ becomes the parameter with the highest Sobol’ indices. *f*_cluster_ remains the parameter with the highest Sobol indices in both the basic and excision model variant but is surpassed by *f*_paramuts_ in the paramutation model after 50-60 generations (Figure 4). This shift in the relative importance of parameters suggests that, consistent with previous work [45], different factors govern the initial spread of P-elements and their abundance in later generations.

Although the excision probability *v* contributes little to variation in P-element copy number at generation 100, it has more influence at generation 10. This is consistent with the expectation that a higher excision probability reduces the rate of copy number increase. The effect of *v* is largely due to interactions with other parameters. In the excision model variant, the first-order index of *v* is 0.029, compared with the total-effect index of 0.057 (paramutation: first-order index = 0.026, total-effect index = 0.045). Because the effective excision rate depends on the frequency of transposition events, an interaction between *v* and *u* is expected. Consistent with this expectation, the interaction between *v* and *u* has the second highest second-order Sobol’ index at generation 10 in both the excision and paramutation model variants (Figure 4).

The shape parameter α of the beta distribution, which determines the strength of selection against P-element insertions outside of piRNA clusters, increases in relative importance over time. For example, in the basic model variant, the total-effect index of α rises from 0.060 at generation 10 to 0.544 at generation 100 (Figure 4). This pattern is consistent with purifying selection shaping P-element dynamics. Once an active host defense reduces the effective transposition rate of the P-element, negative selection becomes the primary driver of deterministic changes in P-element copy number in our model.

### GP model calibration results suggest temperature-dependent fitness effects of P-elements

Lastly, following Langmüller *et al.* 2025 [10], we simulated P-element invasion dynamics for 10^7^ LHS sampled parameter combinations and compared the results with observed P-element invasion dynamics of two EE studies [8,24] to assess whether our simulation model variants can reproduce experimental data. To quantify the agreement between simulated and experimental P-element invasion dynamics, we calculated the normalized root mean square error (NRMSE) between the single predicted P-element copy number and the observed P-element copy numbers of the three evolutionary replicates at each sequenced time point. We then summed these NRMSE values across time points to obtain a single fit metric (NRMSE_sum_). Note that because the two EE studies differ in the number of sequenced time points, their NRMSE_sum_ values are not directly comparable.

All three model variants showed a wide range of NRMSE_sum_ values across both EE studies (Figure S2). For the basic model, NRMSE_sum_ ranged from 0.615 to 41.378 for the hot regime, and from 2.571 to 159.650 for the cold regime. The corresponding NRMSE_sum_ ranges are 0.607 – 37.982 (hot regime) and 2.510 – 147.172 (cold regime) for the excision model, and 0.607 – 18.651(hot regime) and 2.767 – 78.439 (cold regime) for the paramutation model. For the top-ranked parameter combination (i.e., the parameter combination with the lowest NRMSE_sum_ among the 10^7^ sampled data points), the GP surrogates successfully reproduced the experimentally observed P-element invasions (Figure 5A). For the hot regime, the predicted P-element invasions for the top-ranked parameter combination were similar across all three model variants. For the cold regime, the paramutation model predicted a continued increase in P-element copy numbers at later time points, whereas the basic and excision model variant predicted a leveling off, which matched the experimental data more closely. This difference was also reflected in the NRMSE_sum_ values for the 100 top-ranked parameter combinations for the cold regime. The paramutation model had the highest NRMSE_sum_ (2.768, range: 2.768 – 2.802), compared with the excision model (2.510, range: 2.510 – 2.583) and the basic model (2.571, range: 2.571 – 2.653).

**Figure 5.**
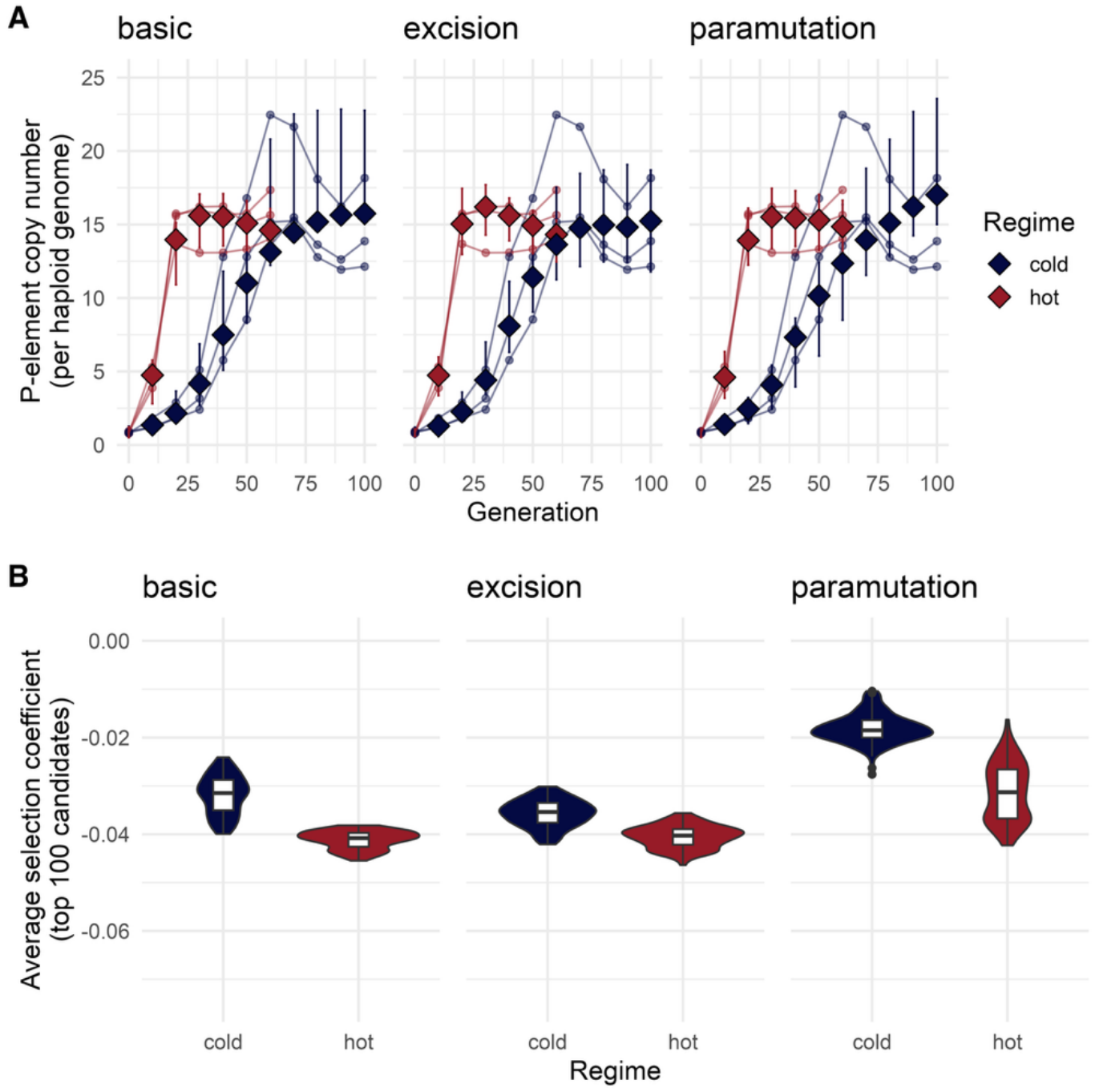
Empirical vs. predicted P-element invasion dynamics. (A) GP predictions using the top-ranked parameter combinations against experimental data for the hot (red) and cold (blue) regime and different model variants (Table 2). Each semi-transparent line displays the empirical P-element invasion dynamics of one evolutionary replicate, with sequenced time points marked by dots; GP predictions are shown as diamonds. Error bars show the 2.5–97.5 percentile range across 100 simulations runs using the individual-based model with the same parameter combination as the corresponding GP. (B) Distribution of the average selection coefficient across the top 100 parameter combinations (i.e., lowest NRMSE_sum_) per temperature regime and model variant. P-element insertions are on average more deleterious in the hot regime.

**Table 2.**
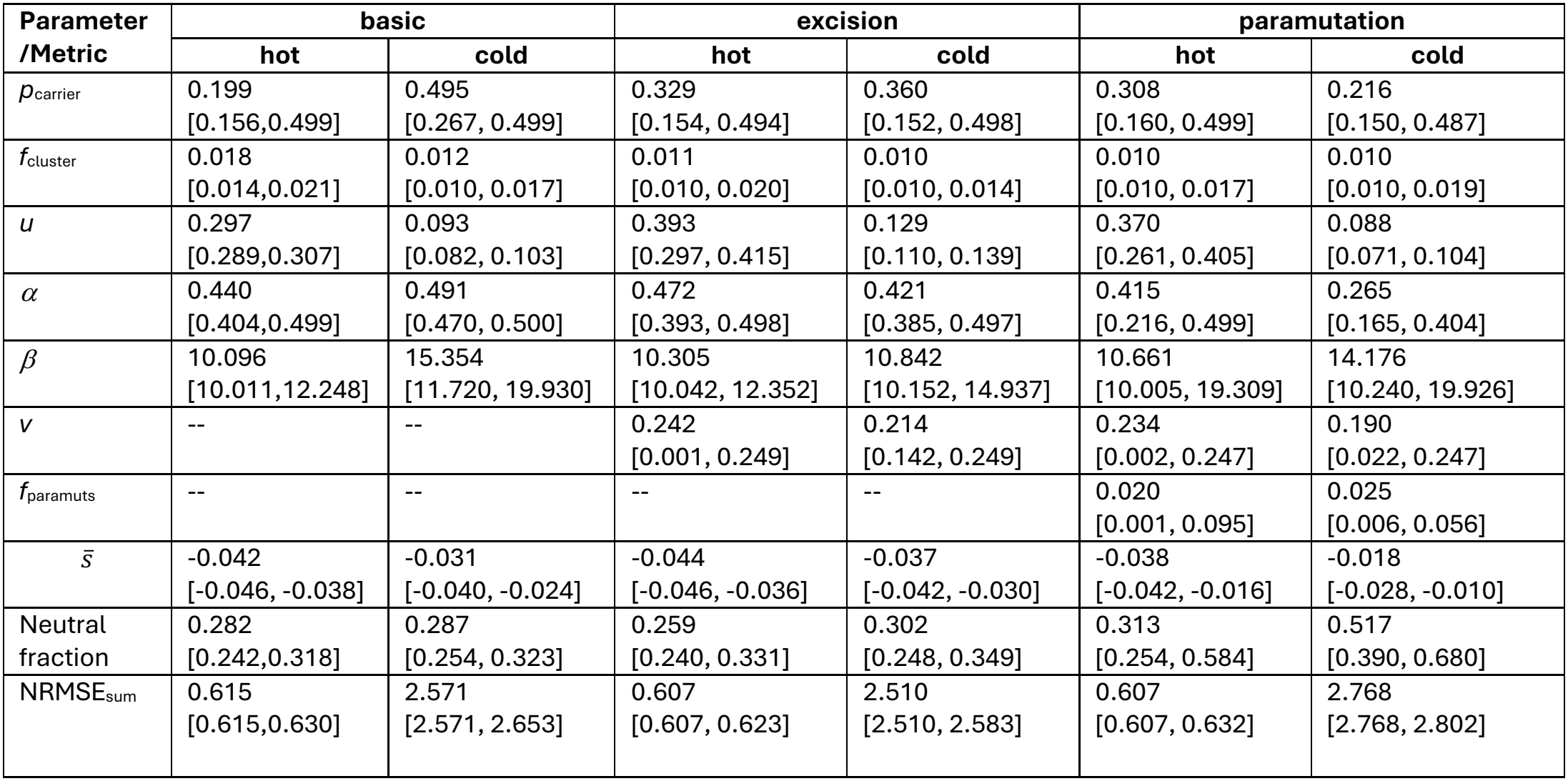
Overview of the 100 top parameter combinations ranked by lowest NRMSE_sum_ from the GP model calibration results (hot and cold regime). *s̅* = mean selection coefficient for P-element insertions outside piRNA clusters (*E*(|*s*|) = |*s̅*| = *α*/(*α* + *β*)). Note that we only model negative selection (i.e., *s <= 0*). Neutral fraction = expected fraction of effectively neutral (i.e., |*s̅*| × *N_e_* ≤ 1) P-element insertions outside piRNA clusters. We used *N*_e_ = 221 for the hot regime, and *N*_e_ = 236 for the cold regime [8]. The first row in each cell shows the parameter values of the parameter combination with the lowest NRMSE_sum_. The brackets in the second row show the range across the 100 top-ranked parameter combinations.

| **Parameter /Metric** | **basic** |  | **excision** |  | **paramutation** |  |
|  | **hot** | **cold** | **hot** | **cold** | **hot** | **cold** |
|---|---|---|---|---|---|---|
| *p*<sub>carrier</sub> | 0.199<br>[0.156,0.499] | 0.495<br>[0.267, 0.499] | 0.329<br>[0.154, 0.494] | 0.360<br>[0.152, 0.498] | 0.308<br>[0.160, 0.499] | 0.216<br>[0.150, 0.487] |
| *f*<sub>cluster</sub> | 0.018<br>[0.014,0.021] | 0.012<br>[0.010, 0.017] | 0.011<br>[0.010, 0.020] | 0.010<br>[0.010, 0.014] | 0.010<br>[0.010, 0.017] | 0.010<br>[0.010, 0.019] |
| *u* | 0.297<br>[0.289,0.307] | 0.093<br>[0.082, 0.103] | 0.393<br>[0.297, 0.415] | 0.129<br>[0.110, 0.139] | 0.370<br>[0.261, 0.405] | 0.088<br>[0.071, 0.104] |
| *α* | 0.440<br>[0.404,0.499] | 0.491<br>[0.470, 0.500] | 0.472<br>[0.393, 0.498] | 0.421<br>[0.385, 0.497] | 0.415<br>[0.216, 0.499] | 0.265<br>[0.165, 0.404] |
| *β* | 10.096<br>[10.011,12.248] | 15.354<br>[11.720, 19.930] | 10.305<br>[10.042, 12.352] | 10.842<br>[10.152, 14.937] | 10.661<br>[10.005, 19.309] | 14.176<br>[10.240, 19.926] |
| *v* | -- | -- | 0.242<br>[0.001, 0.249] | 0.214<br>[0.142, 0.249] | 0.234<br>[0.002, 0.247] | 0.190<br>[0.022, 0.247] |
| *f*<sub>paramuts</sub> | -- | -- | -- | -- | 0.020<br>[0.001, 0.095] | 0.025<br>[0.006, 0.056] |
| $\bar{s}$ | -0.042<br>[-0.046, -0.038] | -0.031<br>[-0.040, -0.024] | -0.044<br>[-0.046, -0.036] | -0.037<br>[-0.042, -0.030] | -0.038<br>[-0.042, -0.016] | -0.018<br>[-0.028, -0.010] |
| Neutral fraction | 0.282<br>[0.242,0.318] | 0.287<br>[0.254, 0.323] | 0.259<br>[0.240, 0.331] | 0.302<br>[0.248, 0.349] | 0.313<br>[0.254, 0.584] | 0.517<br>[0.390, 0.680] |
| NRMSE<sub>sum</sub> | 0.615<br>[0.615,0.630] | 2.571<br>[2.571, 2.653] | 0.607<br>[0.607, 0.623] | 2.510<br>[2.510, 2.583] | 0.607<br>[0.607, 0.632] | 2.768<br>[2.768, 2.802] |

The variance-based sensitivity analyses identified *f*_cluster_, α, *u*, and *f*_paramuts_ as key drivers of variance in P-element invasion dynamics (i.e., they had high Sobol’ indices). We therefore examined whether these parameters are more constrained among the 100 top-ranked parameter combinations than parameters with lower Sobol’ indices, such as *v* or *p*_carrier_. We observed that parameters that contributed strongly to variance in P-element invasion dynamics tended to span only a subset of their sampled range, whereas parameters with smaller contributions (i.e., lower Sobol’ indices) often spanned nearly their entire sampled range (Table 2).

For the hot regime, the top-ranked parameter combination for each model variant indicated strong purifying selection against P-element insertions outside piRNA clusters, with mean selection coefficients of -0.042 (range for the 100 top-ranked parameter combinations: [-0.046, -0.038]) for the basic model, -0.044 ([-0.046, -0.036]) for the excision model, and -0.038 ([-0.042, -0.016]) for the paramutation model (Table 2). We used the effective population size estimate for the hot regime EE study (*N*_e_ = 221) [8] to estimate the proportion of effectively neutral (i.e., |*s̅*| × *N_e_* ≤ 1). P-element insertions under the assumed beta distribution. Based on the mean selection coefficients, 28.2% ([24.2, 31.8%]) of P-element insertions outside piRNA clusters were effectively neutral in the basic model, compared with 25.9% ([24.0, 33.1%]) in the excision model, and 31.3% ([25.4, 58.4%]) in the paramutation model.

The basic model in this study differs from the model used in the main analysis of Langmüller *et al.* (2025) only in the distribution used to model the initial P-element copy number in the isofemale lines. This allows us to compare the results of the two analyses to assess the robustness of our findings. In Langmüller *et al.* (2025), which assessed 10^6^ LHS-sampled parameter combinations, the top-ranked parameter combination had a mean selection coefficient of -0.041 and an effectively neutral fraction of 27.3% [10]. These values closely match the results in this study (see above) and suggest that the model calibration approach is relatively robust to changes in training data points and parameter combinations assessed for the model calibration.

For the cold regime, the top-ranked parameter combinations have lower transposition rates than for the hot regime across all three model variants (Table 2). This finding is consistent with previous studies reporting increased P-element activity at higher temperatures [46,47]. The mean selection coefficient of the top-ranked parameter combination is -0.031 ([-0.040, -0.024]) for the basic model, -0.037 ([-0.042, -0.030]) for the excision model, and -0.018 ([-0.028, -0.010]) for the paramutation model. Assuming an effective population size of *N*_e_ = 236 [8], 28.7% ([25.4, 32.3%], basic model), 30.2% ([24.8, 34.9%], excision model), and 51.7% ([39.0, 68.0%], paramutation model) of P-element insertions outside piRNA clusters were effectively neutral. These results suggest that stronger purifying selection acts against P-element insertions outside piRNA clusters in the hot regime than in the cold regime.

To test whether top-ranked parameter combinations tend to have stronger purifying selection in the hot than in the cold regime, we compared the distribution of average selection coefficients across the 100 top-ranked parameter combinations in each temperature regime. We would like to point out that the paramutation model shows weaker purifying selection and greater variance in mean selection coefficients across the top 100 parameter combinations compared to the basic and excision models (Figure 5B). This is expected, because a higher proportion of paramutable loci can stabilize TE copy numbers at lower selection coefficients [9] and thus, partially substitute for purifying selection. However, even in the paramutation model, we observed a systematic shift toward stronger purifying selection in the hot than in the cold regime (Figure 5B), and the parameter combinations with the lowest NRMSE_sum_ values occupy partially distinct areas in the parameter ranges (Figure S3). For each model variant, the absolute values of selection coefficients were significantly greater in the hot than in the cold regime (one-sided Wilcoxon rank-rum test; *W*_basic_ = 9,881, *W*_excision_ = 9,027, *W*_paramutation_ =9,776; all *P* < 0.001 after Bonferroni correction, n=3), consistent with stronger purifying selection against P-element insertions under hot conditions.

## DISCUSSION

To quantify the relative contributions of TE activity, TE-induced fitness costs, and host defense mechanisms to TE invasion dynamics, we developed a simulation framework tailored to an experimental evolution study tracking the invasion of the P-element and performed variance-based sensitivity analyses. Our results show that the key drivers of P-element invasion dynamics change rapidly over time and interact with one another. Furthermore, calibrating the model to empirical invasion trajectories suggests that P-element induced fitness costs are temperature-dependent.

### Individual-based model assumptions & statistical emulator choice

The simulation framework used in this study is based on an individual-based P-element invasion model implemented in SLiM [22]. Compared to more conventional mathematical frameworks, individual-based models offer the computational flexibility to directly incorporate specific TE characteristics and/or experimental conditions. This allows to model TE invasions with a high level of biological realism. However, we made some simplifying assumptions to keep the individual-based model more tractable.

First, we considered only negative selection against P-element insertions. Although beneficial TE insertions can occur [48–50], we assumed that they are relatively rare. In this case, their contribution to the mean P-element copy number per haploid genome, our model output, was expected to be small. Furthermore, there was no evidence for beneficial P-element insertions in EE studies using the same founder population [51].

Second, we did not explicitly model several aspects of P-element biology that could potentially influence invasion dynamics, such as previously reported insertion preferences into replication origins and 5’UTRs, the loss of P-element insertions through illegitimate recombination, and copy-number-dependent regulation of transposition [3,35,52,53]. Thus, it is important to note that all parameter estimates and results reported in this study should be interpreted only in the context of the model structure and its underlying simplifying assumptions. Incorporating additional aspects of P-element biology into simulation frameworks would allow us to assess their relative importance in shaping P-element invasion dynamics, but this was beyond the scope of the present study.

To efficiently generate the data for a comprehensive variance-based sensitivity analyses, we trained GP surrogate models on a limited number of simulation runs to approximate the behavior of the individual-based P-element invasion model. However, we would like to point out that this statistical emulation approach is not limited to GPs [17]. Other surrogate modeling approaches, such as random forests, support vector machines, and (deep) neural networks are viable alternatives. Neural networks in particular can capture complex, non-linear model behavior and are becoming increasingly attractive, because GPU computing facilitates their training. Since our GP surrogate models accurately reproduced the behavior of the individual-based model across the chosen parameter ranges, we did not explore alternative surrogate modeling approaches in this study.

### Variance-based sensitivity analysis

Our variance-based sensitivity analyses revealed that the key drivers of P-element invasion dynamics can change substantially over just a few dozen generations. They also showed that interactions among multiple parameters can slow P-element invasions. In agreement with previous work [9], we further found that paramutations, when present, can be important drivers of P-element invasion dynamics, even over relatively short evolutionary timescales. However, including paramutations was not necessary to accurately reproduce the observed experimental P-element invasion dynamics. Model variants without this additional host defense mechanism performed at least equally well. We would like to point out that this does not mean that paramutations are absent in experimental *Drosophila* populations during a P-element invasion. Rather, our results suggest that, given our model assumptions, paramutations are not required to reproduce the observed P-element invasion dynamics in the EE studies considered here.

Previous studies have explored TE invasion dynamics in great detail using exploratory approaches, including the roles of piRNA clusters and paramutations in suppressing TE invasions [8,9,11]. Here, we take a complementary approach by using variance-based sensitivity analysis to quantify the relative importance of individual parameters and their interactions. The resulting dimensionless Sobol’ indices allow us to directly compare parameter importance across model variants. We would like to point out that while variance-based sensitivity analysis quantifies how much of the model output variance can be attributed to individual parameters and their interactions, it does not explain the underlying biological mechanisms. In our case, prior knowledge of P-element invasion dynamics facilitates the interpretation of the observed patterns. For more complex models, however, additional simulation runs with the underlying individual-based model may be necessary to further investigate the mechanisms causing the observed Sobol’ indices.

### Temperature-dependent fitness costs of observed P-element invasions

Calibrating our surrogate models against two EE studies conducted at different temperatures revealed that purifying selection against P-element insertions is important for reproducing observed P-element invasion dynamics for all model variants (although paramutations can partially compensate for weaker purifying selection). Interestingly, the strength of selection inferred from the best-fitting parameter combinations differed between the two EE studies. This suggests that P-element-induced fitness costs are temperature-dependent.

We would like to point out that our model calibration approach is based on an *a priori* set of parameter combinations for which P-element invasions are predicted and contrasted to the empirical data. Thus, the calibration results (and reported selection coefficients) are a heuristic ranking of tested parameter combinations and will depend on the *a priori* chosen set. However, we have demonstrated that the results are relatively robust to changes in the sample size of the *a priori* set for the basic model [10].

The inferred stronger purifying selection against P-elements at higher temperature is biologically plausible. P-element activity is associated with hybrid dysgenesis, including gonadal atrophy and sterility, that arises when males carrying the P-element cross with females lacking maternally deposited piRNAs [20]. Previous studies have shown that the severity of hybrid dysgenesis is strongly temperature-dependent, with dysgenesis becoming more severe at higher temperatures [19]. More generally, higher temperatures could impose additional physiological stress on *Drosophila*, with could potentially increase the fitness costs associated with P-element activity [54]. Together, these observations suggest that temperature may influence the fitness consequences of P-element activity, but the mechanisms underlying these differences need to be investigated in future studies.

## ACKNOWLEDGEMENTS

We thank all current and former lab members of the Institute of Population Genetics (Vetmeduni Vienna, AT), who contributed to the maintenance of the experimental *Drosophila* populations over many years. This project has received funding from the AIAS-AUFF Fellowship programme funded by Aarhus University Research Foundation and Aarhus Institute of Advanced Studies (AIAS) at Aarhus University.

## SUPPLEMENTARY FIGURES

**Figure S1.**
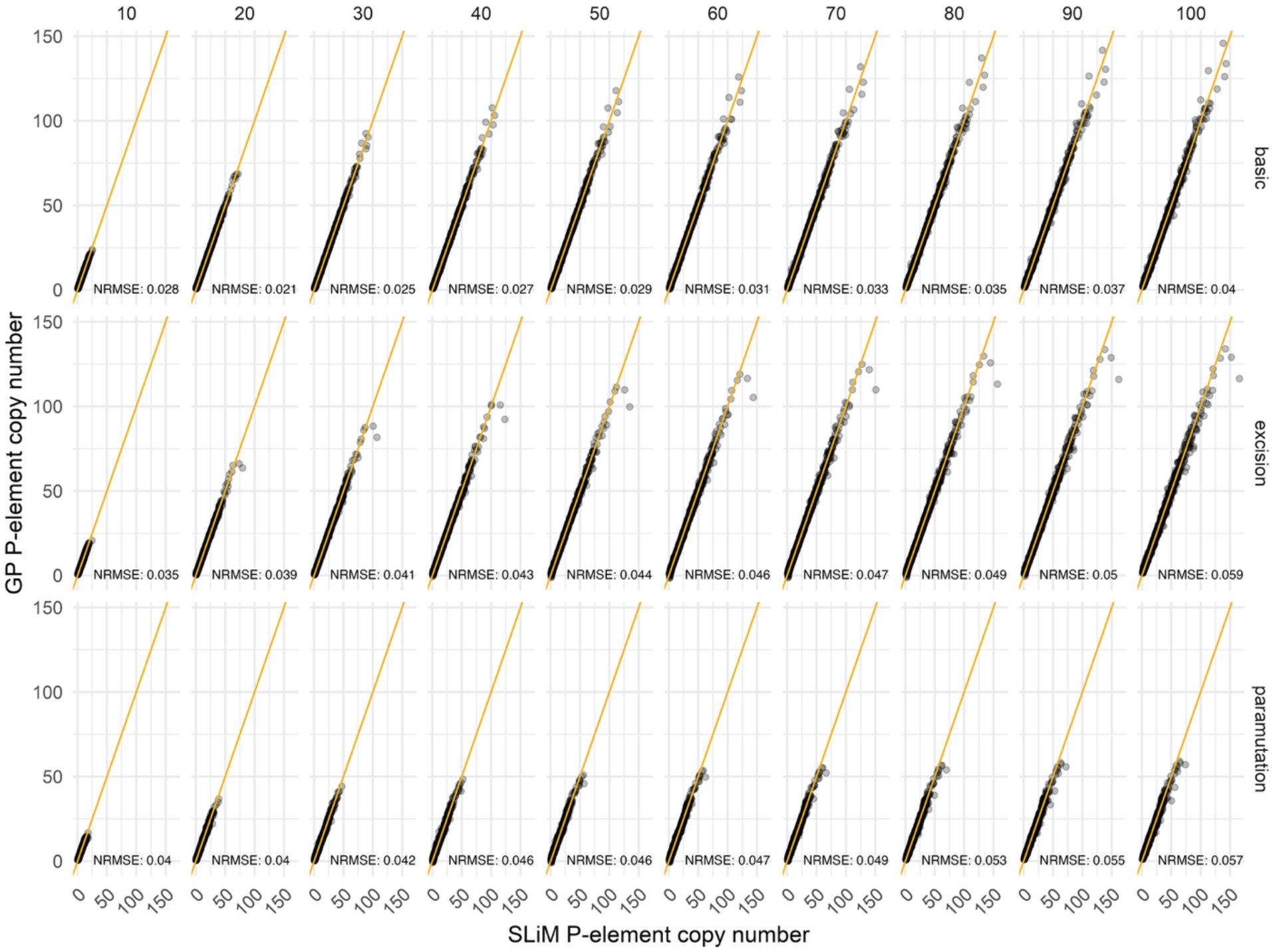
Gaussian Process performance. P-element copy numbers predicted by the trained GP (y-axis) vs. simulated P-element copy numbers using the individual-based model (x-axis), shown separately for the three model types (rows) and split by generation (columns). The golden line is the identity line (*x = y*; i.e., perfect agreement between GP prediction and SLiM simulation result). Normalized root mean square error (NRMSE) for the time points are shown at the bottom right of each panel.

**Figure S2.**
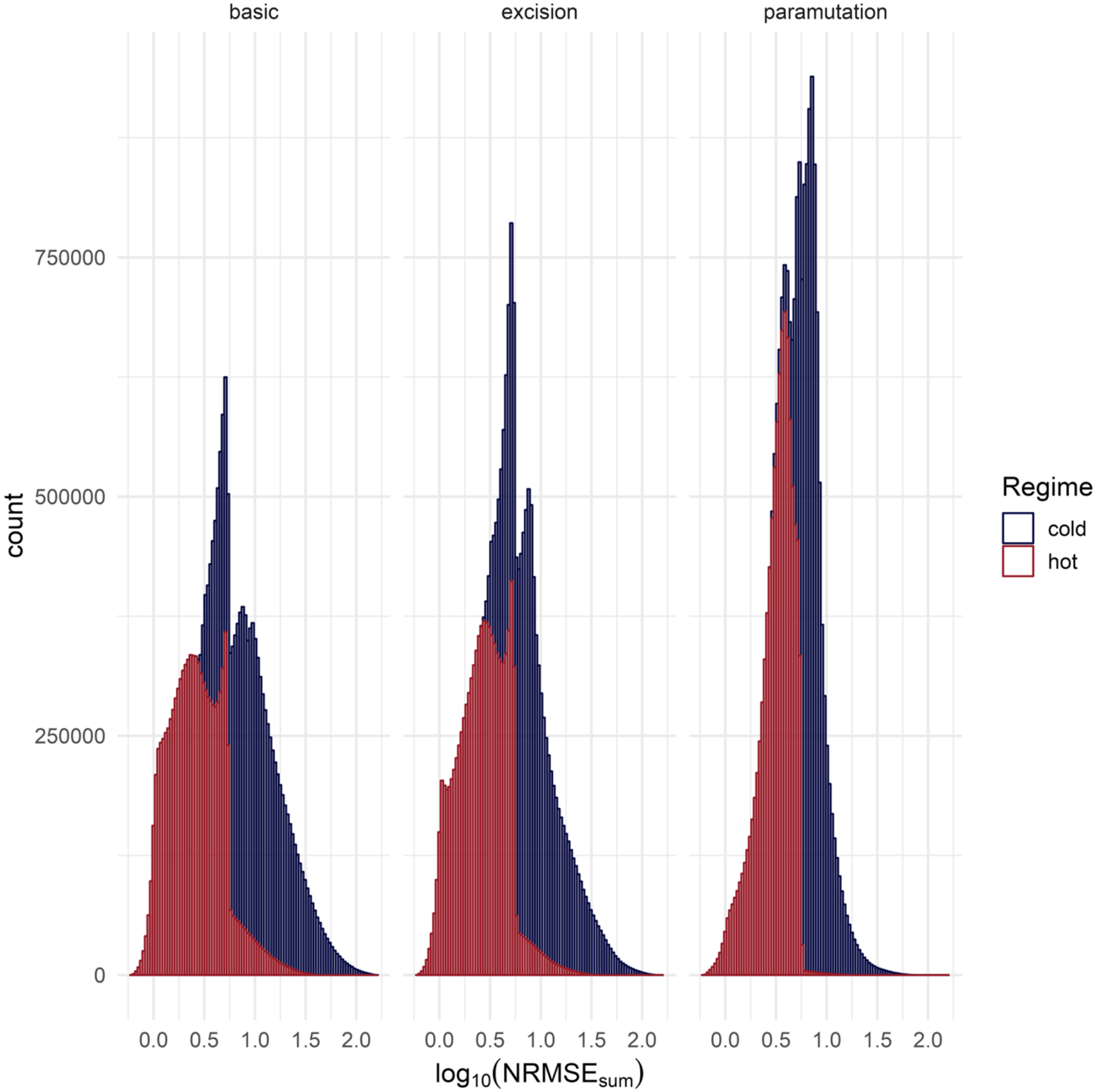
Log_10_-transformed normalized root mean squared error (NRMSE_sum_) distribution for GP predictions. NRMSE displays the level of agreement between GP predictions and empirical data, shown separately for the hot (red) and cold (blue) regime and the three model types (columns). A total of 10^7^ parameter combinations were assessed for each model variant.

**Figure S3.**
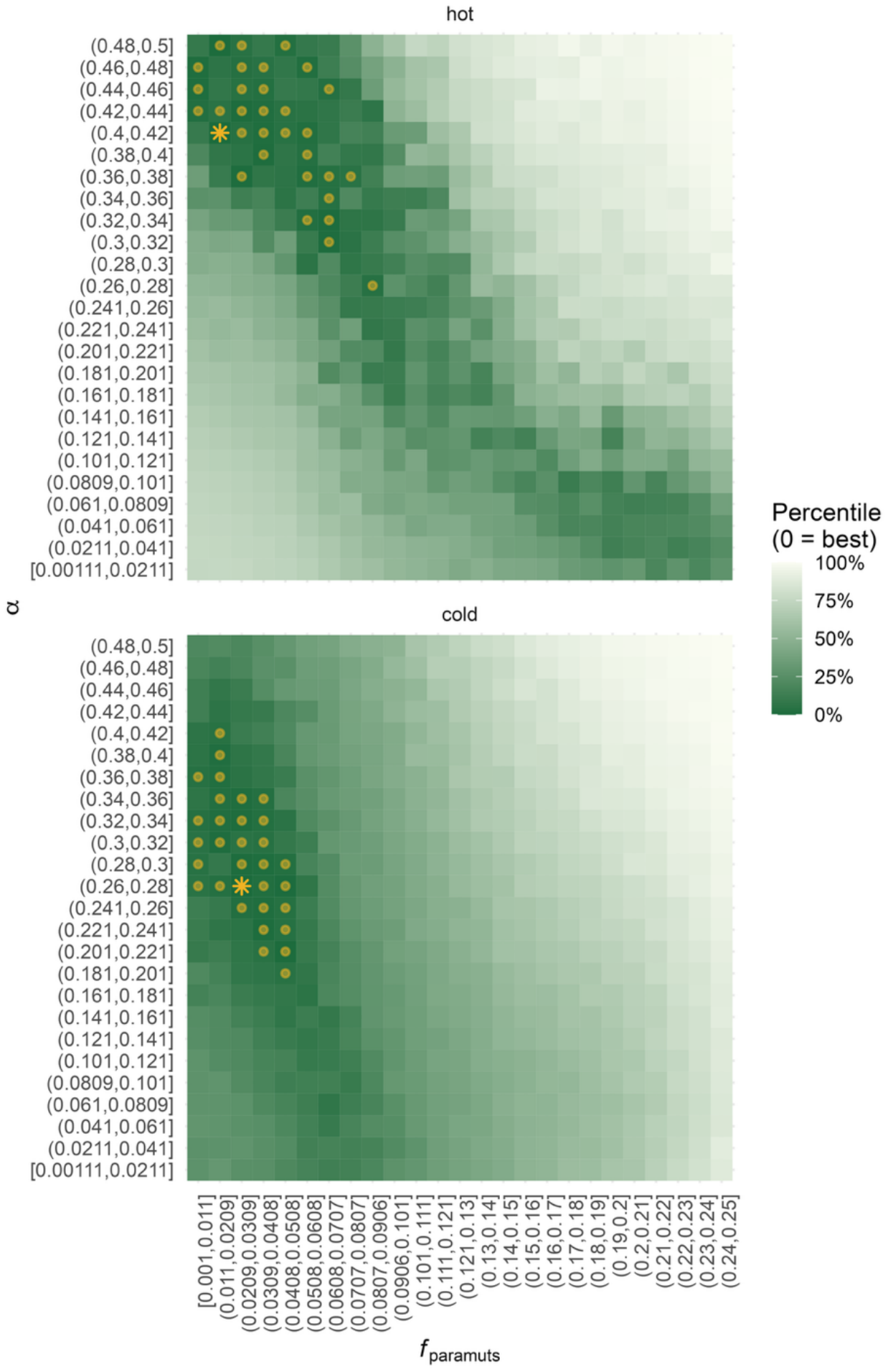
Best-fit region in sampled parameter ranges for the paramutation model (top = hot regime; bottom = cold regime). Heatmap of the minimum NRMSE_sum_ across bins of the fraction of paramutable loci (*f*_paramuts_) and selection parameter α, each divided into 25 bins. NRMSE_sum_ is shown as the per-panel percentile rank, with 0 being the best (i.e., lowest) NRMSE_sum_. The star marks the single best-fit bin per panel. The dots mark bins within the best 5 % of bins by NRMSE_sum_ rank.

